# Role of CC chemokine receptor 4 in a murine model of smoke-induced pulmonary emphysema

**DOI:** 10.64898/2026.12.01.770652

**Authors:** Yukihiro Minegishi, Kento Sato, Yuta Hara, Takashi Nakayama, Takanobu Kabasawa, Mitsuru Futakuchi, Yuto Takamura, Yumiri Suzuki, Yusuke Agatsuma, Sachie Nawa, Hiroki Ota, Hiroaki Murano, Kodai Furuyama, Hiroyoshi Machida, Maki Kobayashi, Hiroshi Nakano, Takako Nemoto, Michiko Nishiwaki, Akira Igarashi, Masafumi Watanabe, Sumito Inoue

## Abstract

Cigarette smoke (CS) is a major cause of chronic obstructive pulmonary disease (COPD), but the mechanisms underlying CS-induced emphysema remain incompletely understood. We previously reported that CC chemokine ligand 17 (CCL17) is involved in lung inflammation in a COPD mouse model. However, the role of its specific receptor, CC chemokine receptor 4 (CCR4), in COPD pathogenesis has not been clarified. In this study, we investigated the role of CCR4 in macrophage recruitment and emphysema development in a CS-induced COPD model.

CCR4 was expressed on alveolar macrophages in both naive and CS-exposed mice. CS exposure increased CCL17 production in mouse lungs. Administration of intranasal CCL17 to mice increased the number of alveolar macrophages, and CCR4 deficiency significantly attenuated this increase. Furthermore, CCL17 substantially increased the migratory ability of RAW264.7 cells. CS exposure increased the number of alveolar macrophages and induced the formation of emphysema in wild-type mice. However, the changes were significantly suppressed in CCR4-deficient mice.

CCR4 plays a critical role in CCL17-mediated macrophage recruitment and emphysema development in COPD. Targeting the CCL17–CCR4 axis may represent a novel therapeutic strategy for COPD.

## Introduction

Chronic obstructive pulmonary disease (COPD) is the fourth leading cause of death worldwide [1]. The morbidity and mortality rates of COPD are expected to increase in the future [2]. This disease is characterized by persistent respiratory symptoms and airflow limitation caused by abnormalities in the airways and alveoli, often resulting from persistent exposure to cigarette smoke (CS) and air pollution [3, 4]. Accumulation of inflammatory cells, such as alveolar macrophages, neutrophils, and lymphocytes, is observed in the lungs of patients with COPD [5, 6], with the number of alveolar macrophages in the bronchoalveolar lavage fluid (BALF) significantly increased in smokers and correlated with the progression of emphysema [7–9]. Alveolar macrophages contribute to the recruitment of inflammatory cells such as neutrophils, cytotoxic lymphocytes, and macrophages in the lungs through the secretion of various cytokines and chemokines, causing persistent inflammation that damages the alveolar walls and results in the formation of emphysematous lesions [10, 11]. In COPD, the ability of the airway lumen to dilate is primarily weakened by emphysematous lesions, causing peripheral airway collapse and airflow obstruction, as shown by pulmonary function tests.

In a previous observational study of outpatients with COPD at our institution, we found that CC chemokine ligand 17 (CCL17) is a significant predictive biomarker of impaired pulmonary function [12]. Furthermore, we have reported in basic studies using mice that the increase in the number of cells, mainly macrophages, in BALF induced by smoking stimulation and the formation of elastase-induced emphysema in C57BL/6 mice were enhanced by the administration of CCL17; contrarily, these effects were suppressed in CCL17−/− mice, [13]. CC chemokine receptor 4 (CCR4) is one of the chemokine receptors present on the plasma membrane as a seven-transmembrane receptor and is a specific receptor for CCL17 [14]. It was reported to be mainly expressed on Th2 cells, cutaneous lymphocyte antigen-positive skin homing T cells, and regulatory T cells [14]. However, recent studies have reported that CCR4 is also expressed on non-lymphoid cells, including monocytes, eosinophils, basophils, macrophages, and platelets [15]. CCL17 and CC chemokine ligand 22 (CCL22) are CCR4 ligands that regulate the migration of Th2 cells mainly by activating CCR4 [14]. In addition, other studies reported that the CCL17-CCR4 pathway may be involved in the function and migratory ability of macrophages.

CCL17 administration to rats following subarachnoid hemorrhage enhanced the M2 differentiation of macrophages in brain tissue [16], and a CCR4 inhibitor suppressed monocyte/macrophage migration to brain tissue in Lipopolysaccharide (LPS) -treated mice [17]. Furthermore, Belperio et al. reported that in a bleomycin-induced pulmonary fibrosis model, CCL17 neutralization reduced the number of macrophages in the BALF from mice [18]. These results suggest that the CCL17-CCR4 pathway regulates macrophage function and migration to tissues and is involved in tissue inflammation and that CCR4 is associated with macrophage function in lung tissue.

Furthermore, previous studies suggest that the formation of emphysema, the primary pathology of COPD, results from small airway disease and parenchymal destruction due to a coordinated response between airway epithelial cells and immune cells. Histological studies have shown that as COPD progresses, both innate immune cells, including macrophages and CD8+ T cells, and adaptive immune cells increase their infiltration into the small airway wall [19, 20]. Recent single-cell analyses of human distal airways suggested region-specific loss of epithelial differentiation in COPD. In the preterminal and terminal bronchiolar region, loss of terminal airway-enriched secretory cells and endothelial capillary cells, increased frequency of CD8+ T cells, and enhanced interferon-γ signaling were observed [21]. Within this multicellular network, alveolar macrophages have been conceptualized as key “orchestrators” of COPD pathophysiology, given their marked increase and localization to sites of alveolar destruction and their capacity to releasevcytokines/chemokines, oxidants, and elastolytic enzymes; experimental evidence also supports a causal role for matrix metalloproteinase in smoke-induced emphysema [8, 22]. Following these concepts, our previous studies using various mouse models have also demonstrated that the migration of inflammatory cells into the alveolar space is associated with the development of emphysematous changes, a characteristic histopathological feature of COPD [13, 23–25]. These findings suggest that the accumulation of inflammatory cells in the alveolar space reflects underlying inflammation in the lung parenchyma and is associated with the pathogenesis of inflammation-related lung diseases [26].

Thus, we hypothesized that CCR4 is involved in smoking-induced lung tissue inflammation and contributes to the formation of emphysema via macrophage accumulation. To validate this hypothesis, we administered intranasal CCL17 to CCR4−/− mice and subjected CCR4−/− mice to short- and long-term CS exposure. In addition, we examined the migratory ability of macrophages induced by CCL17 using a mouse monocyte macrophage cell line.

## Materials and Methods

### Ethics statement

All human research performed in this study was in compliance with the Declaration of Helsinki and approved by the Yamagata University Faculty of Medicine’s ethics committee (approval number; 2025-120, approval date Augst 12, 2025). Participants were assured of their confidentiality and informed through opt-out procedure. All animal experiments were approved by the Animal Experimentation Committee of the Yamagata University Faculty of Medicine (approval number: R2083; date of approval: December, 22, 2020). All experimental procedures were performed in accordance with the Yamagata University Faculty of Medicine’s animal welfare regulations and the ARRIVE guidelines (Animal Research: Reporting of In Vivo Experiments) 2.0.

### Immunohistochemistry for CCR4 in human lung tissue

Human lung tissue specimens were obtained from patients with lung cancer. Patients were classified into a never-smoker without COPD group and smoker with COPD group. The clinical characteristics of the study participants are summarized in Supplemental Table E1. Immunohistochemical staining was performed using the BOND RXm automated staining platform (Leica Biosystems, Nussloch, Germany) according to the manufacturer’s instructions. For CCR4 detection, sections were incubated with a rabbit polyclonal anti-CCR4 primary antibody (Abcam, Cambridge, UK) at a dilution of 1:200. Histopathological images of all patients who underwent observation and analysis were presented in Supplemental Figure E1.

### Mice

CCR4-/- mice provided by Kindai University were used for the experiments [15]. 9-10 week-old male C57BL/6 mice (CLEA Japan, Tokyo, Japan), CCR4-/- and CCR4+/+ littermates mice were housed in standard cages (1-3 mice per cage) in a temperature-controlled room with a 12/12 h light/dark cycle and were fed with a normal diet (Oriental Yeast Co, Tokyo, Japan). In experiments using mice, the mice were placed under deep anesthesia using a mixture of Ketalar and Selactar, and then euthanized.

### Cigarette smoke exposure model

Mice were exposed to air or CS (5 commercial non-filtered cigarettes; Peace®, Japan Tobacco Inc., Japan) for 30 minutes, twice per day, using a whole-body smoking exposure apparatus (INH03-CIGR01A; MIPS, Osaka, Japan) [13]. After 24 weeks of exposure, lung tissues were collected and evaluated for histological changes. In another experiment, CS exposure was performed for 2 days, and BAL was performed on the following day.

### BAL

BAL was performed by infusing 1 ml of Hanks’ balanced salt solution containing 0.5 mM ethylenediamine tetra acetic acid three times via a 20-gauge catheter inserted into the trachea. Total cell numbers were counted using a hemocytometer. BAL cells were fixed on slides by a cytospin at 1000 rpm for 5 min and stained with Diff Quick solution (International Reagents Corp., Kobe, Japan). A total of 200 cells were counted to estimate the number of cell fractions.

### CCL17 Instillation Model

Mice were intranasally administered with recombinant CCL17 (R&D Systems, Minneapolis, MN, the USA) (500 ng/80 μl PBS) under light anesthesia for 2 days. On the following day, BAL was performed.

### Histological Analysis

The lungs were fixed by intratracheal instillation of 4% paraformaldehyde at a constant pressure of 25 cmH_2_O, and paraffin-embedded lung blocks were prepared. Then, 3-μm-thick lung sections were stained with hematoxylin and eosin. MLI was measured using a light microscopy at a magnification of 200x as a measure of interalveolar septal wall distance. MLI was obtained by dividing the length of a line drawn across the lung section by the total number of intercepts sections encountered in 50 lines per mouse lung, as described previously [27]. DI was analyzed with 50 equally spaced points per field on a transparent sheet. Referring to previous reports, destruction was assessed when the tissue on the points met one or more of the following criteria: (a) at least two defects in the alveolar wall, (b) at least two ruptures in the luminal parenchyma of the alveolar ducts, (c) obvious morphological abnormalities, and (d) classical emphysematous lesions. DI was calculated by dividing the number of destroyed alveoli by the total number of alveoli underlying the points. MLI and DI was determined by evaluating 10 fields of view per an individual lung tissue [28].

### Immunohistochemistry

Paraffin-embedded whole lung tissue was stained with CCR4 antibody (Invitrogen, Waltham, MA, the USA) or control antibodies, further treated with horseradish peroxidase (HRP)-conjugated IgG (PROMEGA, Madison, WI, the USA), and followed by color development in 3,3’-diaminobenzidine tetrahydrochloride (Takara Bio, Shiga, Japan). Nuclei were then contrast stained with hematoxylin; to determine from which cell type CCR4 was generated, mice were exposed to smoking and lung tissue was double-stained with CCR4 and pan-cytokeratin.

### Immunofluorescence staining

Cells in bronchoalveolar lavage fluid were fixed with 4% paraformaldehyde for fifteen minutes. Samples were blocked with PBS, including 10% goat serum for thirty minutes. Before the staining, the macrophages were re-blocked with fab fragment goat anti-mouse IgG (H+L) (0.1 mg/ml) for 1 hour, then incubated with primary antibodies overnight at 4℃. Rabbit polyclonal anti-CCR4 (1:100 dilution), and rat monoclonal anti-CD68 (1:200 dilution) were used for primary antibodies. Samples were washed in PBS and incubated with secondary antibodies coupled to Alexa Fluor® 555 goat anti-rabbit IgG (1:200 dilution), Alexa Fluor® 594 donkey anti-rat IgG (1:1000 dilution), or Alexa Fluor® 488 donkey anti-rabbit IgG (1:1000 dilution). All slides were imaged using a BX50 microscope (OLYMPUS CORPORATION, Tokyo, Japan).

### RNA isolation and quantitative real-time polymerase chain reaction

Total RNA was extracted from the cells and lung tissue using TRIzol reagent (Molecular Research Center, Inc., Cincinnati, Ohio, USA) according to the manufacturer’s instructions. cDNA was synthesized from total RNA using SuperScript IV (Invitrogen, Waltham, Mass. Waltham, MA, USA). Quantitative real-time polymerase chain reaction (PCR) was performed using the StepOne Real-Time PCR System (Applied Biosystems, Foster City, CA, USA) according to the manufacturer’s instructions. Supplemental Table E2 shows the primers used in this study. The amplification program comprised one cycle at 95℃ for 20 s, followed by 40 cycles at 95℃ for 3 s and at 60℃ for 30 seconds. The concentration of cDNA was normalized to that of Glyceraldehyde-3-phosphate dehydrogenase (GAPDH).

### Cell culture

RAW264.7 cells (mouse monocyte macrophage cell line, purchased from KAC (Kyoto, Kyoto, Japan)) were cultured in DMEM containing 10% fetal bovine serum, L-glutamine, 1% antibiotic antifungal solution (penicillin 100 units/ml, streptomycin 100 μg/ml, and amphotericin B 0.025 μg/ml, Gibco) in a humidified incubator at 37℃, 5% CO_2_.

### Western blotting

RAW264.7 cells were lysed in ice-cold radioimmunoprecipitation assay lysis buffer with 50 mM Tris-HCl, pH 7.5, 150 mM NaCl, 1 mM EDTA, 0.1% NP-40, 1 mM DTT, 0.1% SDS, 100 mM PMSF, 100 mM NEM, 100 mM iodoacetamide, and 1% phosphatase inhibitor. The protein concentration was determined using the Bicinconic acid (BCA) protein assay (BioRad Laboratories, Inc., Hercules, CA, the USA).

Proteins at similar concentrations were electrophoresed on a 10% sodium dodecyl sulfatepolyacrylamide gel and were electrotransferred into a polyvinylidene fluoride membrane (GE Healthcare UK Ltd., Little Chalfont, the UK). The membranes were blocked with 5% milk or 5% bovine serum albumin and were then treated with CCL17 antibody (1:1000 dilution; Abcam, Cambridge, the UK), CCR4 antibody (1:500 dilution; Abcam, Cambridge, the UK) or β-Tubulin antibody (1:5000 dilution; Cell Signaling Technology, Danvers, MA, the USA), followed by HRP-conjugated IgG (PROMEGA). Immunoreactive bands were detected using the ECL kit (Amersham Biosciences, Piscataway, NJ, the USA). β-Tubulin was used as a loading control.

### Chemotaxis assay

The chemotaxis assay of RAW264.7 cells was performed using the CytoSelect TM cell migration assay (8 μm pore size) (Cell Biolabs, San Diego, CA) according to the manufacturer’s instructions. RAW264.7 cells were starved overnight and then seeded at a concentration of 1 x 10^6^ cells/ml and stimulated with recombinant CCL17(1000 ng/ml) for 6 hours.

### siRNA transfection

A set of four siGENOME mouse CCR4 siRNAs (Horizon Discovery Group plc, Cambridge, UK, target sequences: CAAGAUCGUUUUCAUGGAUG, GCAAGGACCCUGACCUAUG, GGAGAAAUUUCCGCAAGUAC, and GAGCAGUGCGCAUGAUCUU) were used for CCR4 knockdown. Control transfection was performed using Stealth RNAiTM siRNA negative control, Med GC (12935300, Thermo Fisher Scientific) as nonsense siRNA for CCR4. RAW264.7 cells were transfected according to the manufacturer’s instructions. Briefly, the medium was changed to Opti-MEM 2 hours prior to transfection, and a set of four siGENOME were diluted in Opti-MEM containing the transfection reagent and incubated at room temperature for 15 min. Next, a final concentration of 25 nmol/mL siRNA was added to the culture medium. After 4 hours of incubation, the medium was changed to DMEM and cells were incubated for another 20 hours. Knockdown of CCR4 was confirmed via Western blotting.

### Statistical Analysis

Data were expressed as mean ± standard deviation. Differences between the two groups were assessed using *t*-tests. The Tukey-Kramer test was employed for the analysis between three or more groups. *P* < 0.05 was considered to indicate statistical significance. All statistical analyses were conducted using the JMP software version 14 (SAS Institute, Cary, NC, USA).

## Results

### Human and Mouse Alveolar Macrophages Highly Express CCR4

To identify CCR4-expressing cells in the lung, we performed immunohistochemistry on human lung specimens. As shown in Figure 1A, CCR4 was highly expressed in alveolar macrophages in both non-smokers and patients with COPD. In mice, CCR4 expression was identified by immunohistochemistry on alveolar macrophages in both air and cigarette smoke-exposed mice lung tissue (Figure 1B). To evaluate CCR4 expression in cells in the alveoli, CCR4+/+ mice were exposed to CS for 2 days, and BAL was performed the following day. In the BALF from CCR4+/+ mice, CCR4 was consistently stained with CD68+ cells, suggesting that it is expressed in alveolar macrophages. CCR4 expression in macrophages was observed with or without CS exposure (Figure 1C-D).

**Figure 1.**
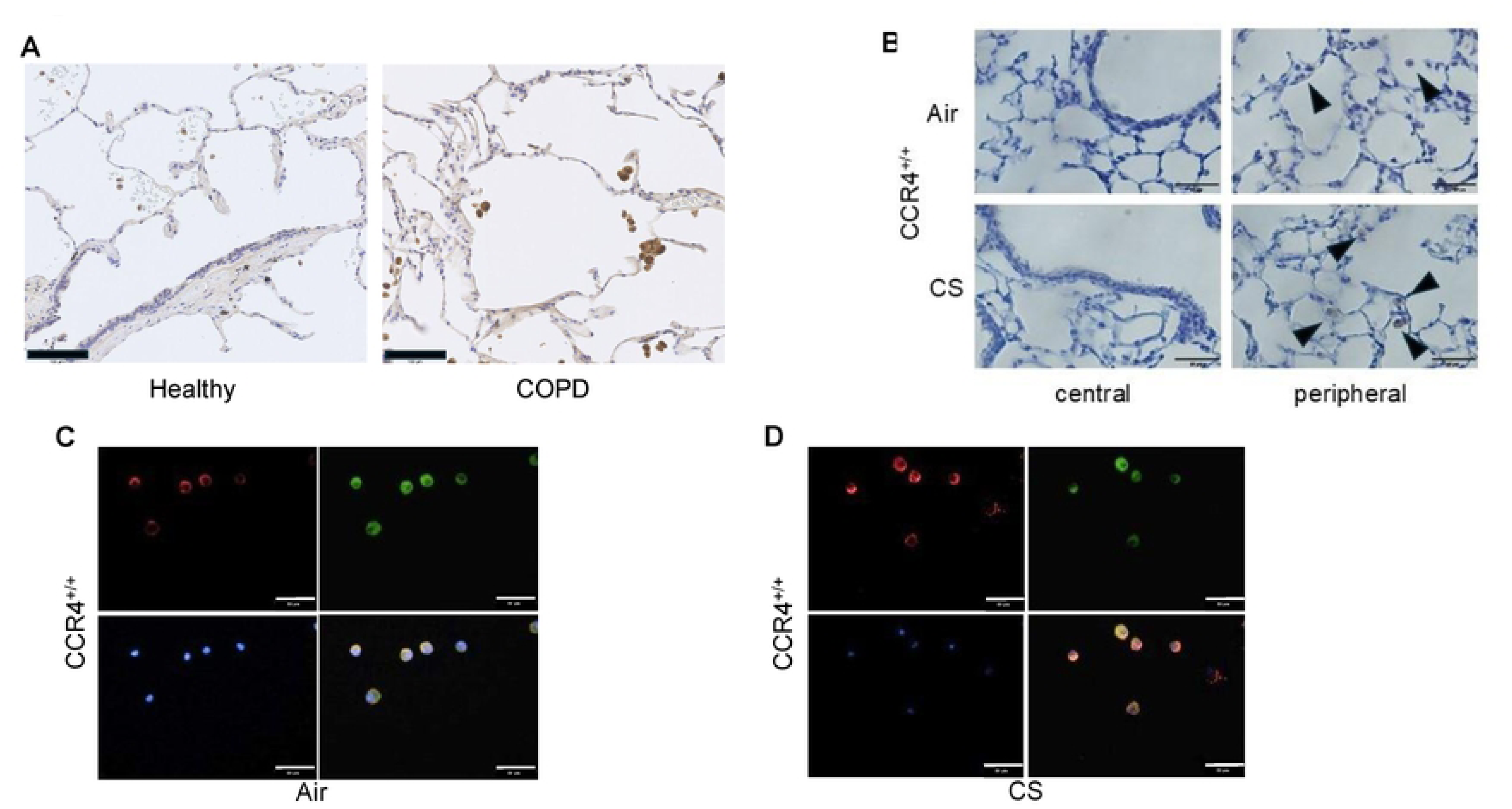
CCR4 expression in human and mouse lung. (A) Immunohistochemistry of lung sections from healthy subjects and COPD patients stained with anti-CCR4 antibody. Arrowheads indicate CCR4-positive cells. (B) Mice were exposed to cigarette smoke (CS) or air for 24 weeks. Immunohistochemistry of lung sections from CS- or air-exposed mice stained with the anti-CCR4 antibody. The arrowheads indicate CCR4-positive cells. (C–D) Mice were exposed to CS or air for 2 days. (C) Fluorescent immunostaining of bronchoalveolar lavage fluid from air-exposed mice stained with CD68 (red), CCR4 (green), DAPI (blue), and Merge. (D) Fluorescent immunostaining of bronchoalveolar lavage fluid from CS-exposed mice stained with CD68 (red), CCR4 (green), DAPI (blue), and Merge.

### CS Increases CCL17 Expression in Mouse Lung

To examine CS-induced cytokine production in mouse lungs, C57BL/6 mice were exposed to CS for 2 days. CS exposure markedly increased the mRNA and protein expressions of CCL17 in mouse lungs (Figure 2A-C), whereas no significant changes were observed in the mRNA expression of *Ccl22*, a specific CCR4 ligand, or Interleukin-1β (*Il1β*) and Tumor necrosis factor α *(Tnfα)*, typical proinflammatory cytokines, upon CS exposure (Figure 2D-E).

**Figure 2.**
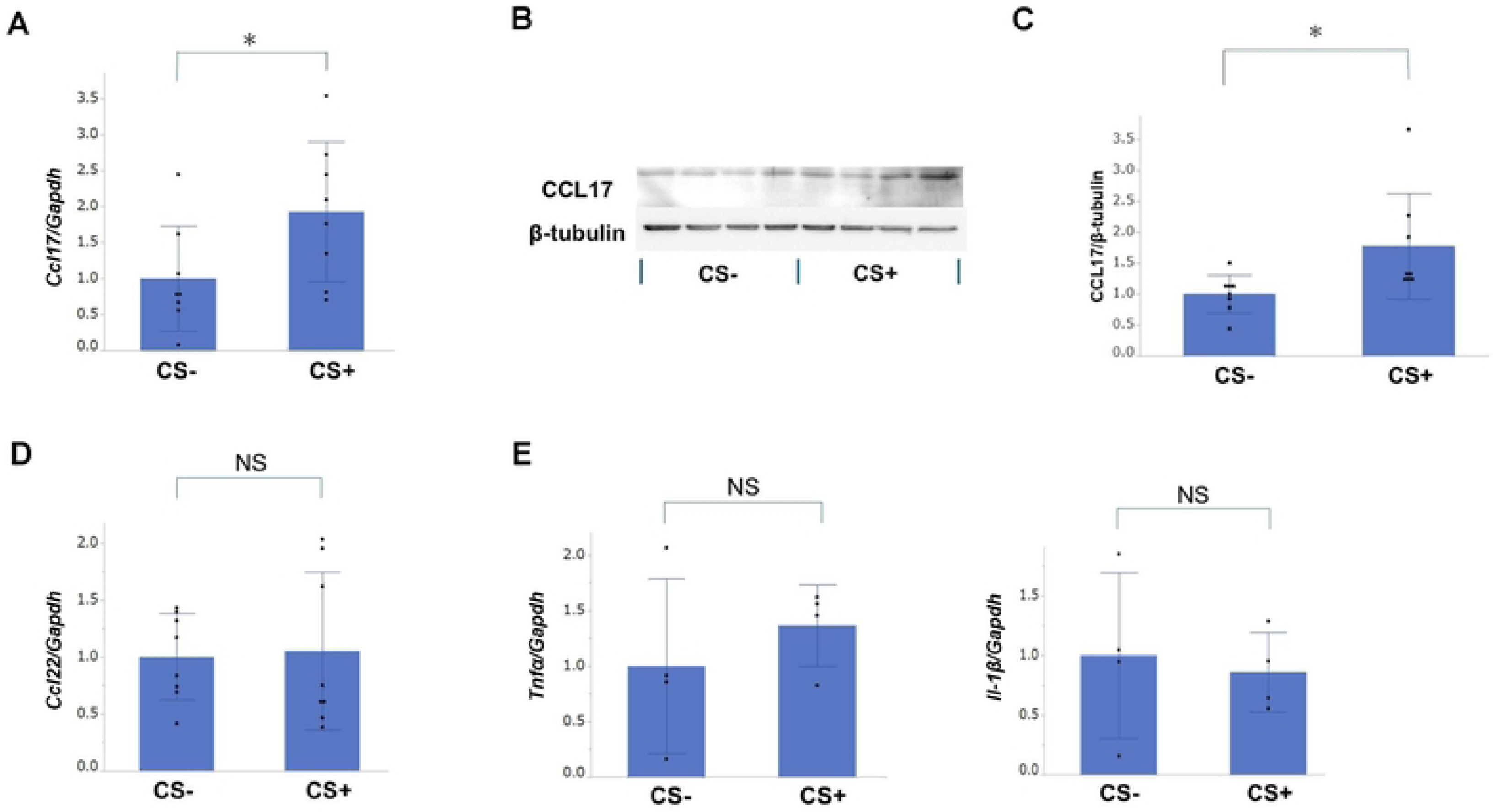
Cytokine production in mouse lungs by smoking exposure. (A–E) C57BL/6 mice were exposed to CS for 2 days. Total RNA was extracted and examined via real-time PCR, and the protein expression of CCL17 was examined via Western blotting. (A) CCL17 mRNA expression by CS exposure. Each group consists of 8 mice. Data are expressed as mean ± standard deviation. (B) Graphical depictions of Western blotting. (C) Protein concentrations were measured using a densitometer. CCL17 was normalized to β-tubulin. Concentrations are expressed as fold change compared with air exposure. Each group consists of 8 mice. Data are expressed as mean ± SD. (D) CCL22 mRNA expression by CS exposure. Each group consists of 8 mice. Data are expressed as mean ± SD. (E) *Tnfα* and *Il1β* mRNA expressions by CS exposure. Each group consists of 4 mice. Data are expressed as mean ± SD. Statistical differences were analyzed using Student’s *t*-test. \**P* < 0.05 comparing air exposure with CS exposure.

### CCL17 Induces Macrophage Migration

To evaluate the role of CCL17 in mouse lung, recombinant CCL17 (500 ng/body) or the same amount of PBS was intranasally administered to CCR4+/+ and CCR4−/− mice under anesthesia for 2 days, and BAL was performed on the following day. In CCR4+/+ mice, CCL17 increased the concentration of total cells in BALF (Figure 3A), consistent with previous report [13]. Most of the increased cells were macrophages (Figure 3B), and no significant increase in the neutrophils (Figure 3C) or lymphocytes (Figure 3D) cell concentration was observed after CCL17 administration.

**Figure 3.**
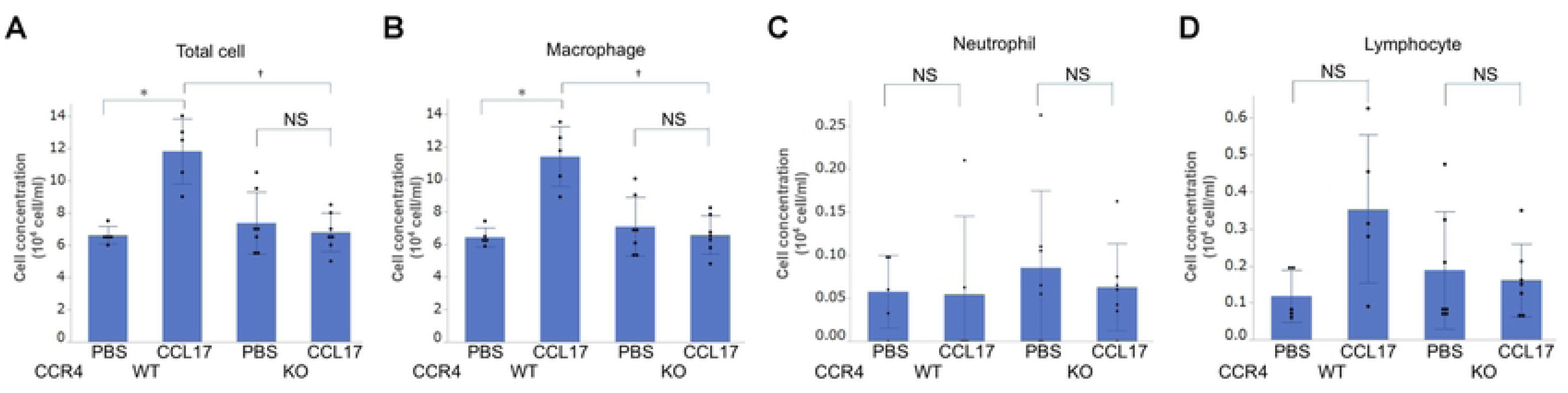
Macrophage accumulation in mouse lungs by CCL17. (A–D) CCR4−/− mice were intranasally administered 500 ng of CCL17 or PBS for 2 days, and BAL was performed the next day. (A) The total cell counts in BALF, (B) macrophage count in BALF, (C) neutrophil count in BALF, and (D) lymphocyte count in BALF were quantified. Each group consists of 5–7 mice. Data are expressed as mean ± SD. Statistical differences were examined using the Tukey–Kramer test. \**P* < 0.05 comparing CCR4+/+ mice/PBS administration with CCR4+/+ mice/CCL17 administration. †*P* < 0.05 comparing CCR4−/− mice/CCL17 administration with CCR4+/+ mice/CCL17 administration.

Furthermore, CCL17 administration did not significantly increase the total cell and macrophage concentrations in CCR4−/− mice. Thus, the CCL17-CCR4 pathway is likely involved in the accumulation of macrophages in mouse lung. To further explore the effect of CCL17 on alveolar macrophages, we treated the mouse macrophage cell line RAW264.7 with recombinant CCL17 and evaluated the changes in their migratory ability. Within the range of the target cell concentration, a positive correlation was observed between the cell concentration of the RAW264.7 cell and fluorescence intensity (Figure 4A) consistent with previous report [29]. As shown in Figure 4B, CCL17 stimulation increased the number of migratory cells compared with the control. The effect of CCR4 knockdown on the migratory ability of RAW264.7 cells by CCL17 was evaluated. Western blotting (Figure 4C) confirmed the decrease in CCR4 expression by siRNA transfection. In RAW264.7 cells transfected with the negative control, CCL17 stimulation significantly increased the number of migratory cells (Figure 4D). In contrast, in RAW264.7 cells transfected with CCR4 siRNA, the increase in the number of migratory cells induced by CCL17 stimulation was suppressed.

**Figure 4.**
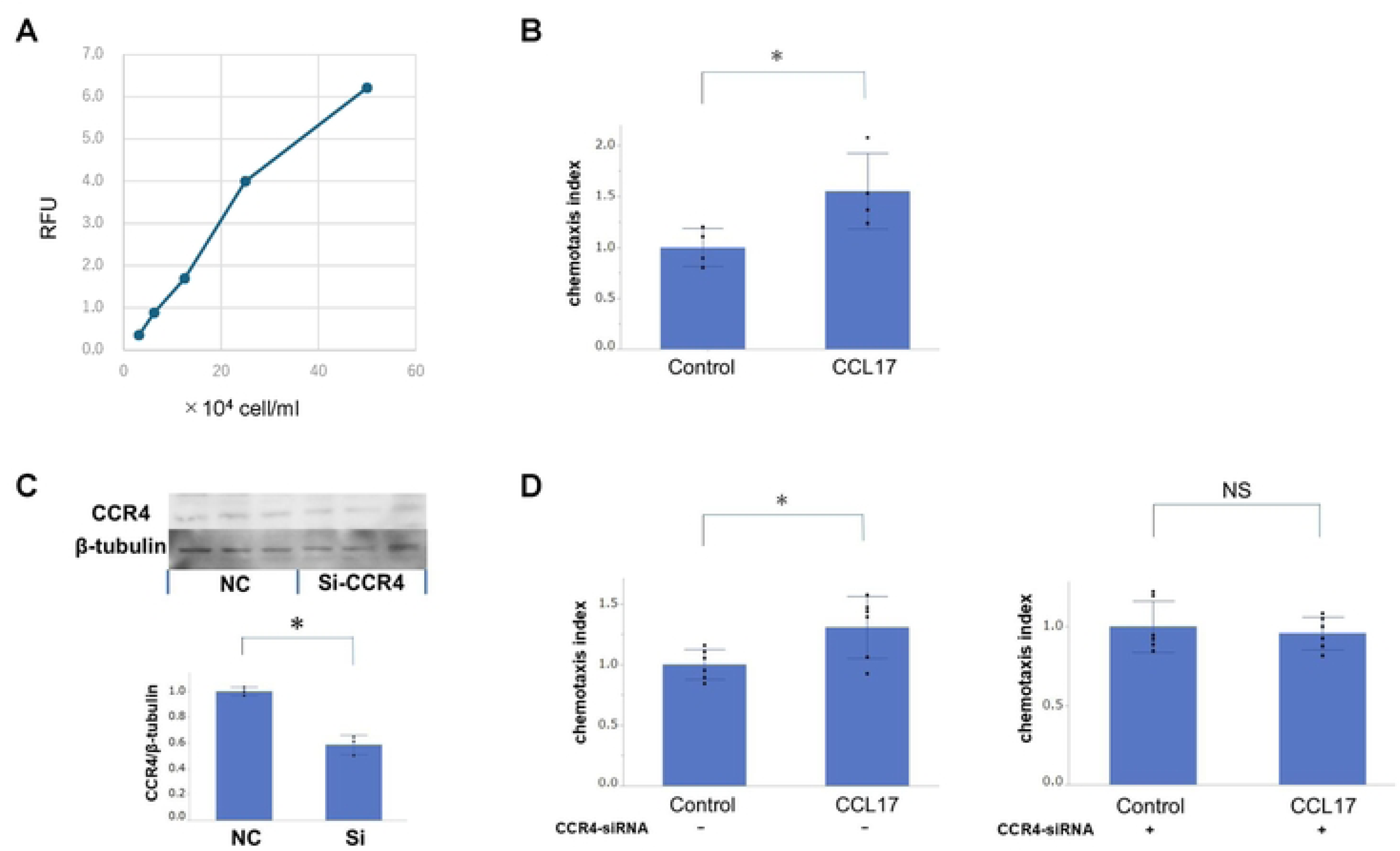
Alteration of the migratory ability of RAW264.7 cells by CCL17. (A–B) RAW264.7 cells were starved overnight and then stimulated with CCL17 at 1000 ng/mL or the same amount of PBS for 6 h to assess their migratory ability. (A) Standard curve of RAW264.7 cells. (B) Change in the migratory ability of RAW264.7 cells by CCL17 stimulation. Cell migratory ability was expressed as the ratio of the fluorescence values of the CCL17 group to the control group (n = 4 for each group). Data are expressed as mean ± SD. (C–E) RAW264.7 cells were transfected with CCR4 siRNA and stimulated with CCL17 at 1000 ng/mL or the same amount of PBS for 6 h to assess migratory ability. (C) Graphic depictions of Western blotting of CCR4 in cell extracts and quantification of protein concentration using a densitometer. CCR4 was normalized to β-tubulin. Concentrations were expressed as fold change compared to the negative control (n = 3 for each group). Data are expressed as mean ± SD. (D, E) Alteration of CCL17 macrophage migration by CCR4 knockdown. Cell migratory ability was expressed as the ratio of the fluorescence values of the CCL17 group to the control group (n = 6 for each group). Data are expressed as mean ± SD. Statistical differences were analyzed using Student’s *t*-test. \**P* < 0.05 when comparing the control and CCL17 groups.

### CCR4 Deficiency Reduces CS-Induced Macrophage Increase and CS-Induced Emphysema in Mouse Lungs

To examine the effect of CCR4 deficiency on alveolar macrophage accumulation, CCR4−/− mice were exposed to CS. Although baseline concentrations of total cells and macrophages in the BALF were comparable between CCR4+/+ and CCR4−/− mice, 2-day CS exposure significantly increased these populations in CCR4+/+ mice compared to their non-exposed counterparts. CS-induced increases in the total cell and macrophage concentrations were also observed in the BALF from CCR4−/− mice; however, these changes were significantly reduced compared with those in CCR4+/+ mice (Figure 5A–B). As for neutrophils, CS-induced increases in cell concentrations were observed in CCR4−/− mice (Figure 5C); however, no significant changes in cell concentrations were observed in lymphocytes with CS exposure (Figure 5D). Next, to evaluate the effect of CCR4 deficiency on CS-induced emphysema, CCR4−/− mice were exposed to CS for 24 weeks. In CCR4+/+ mice, emphysematous changes, such as airspace enlargement and macrophage accumulation, were observed after CS exposure. CCR4−/− mice also exhibited CS exposure-induced emphysema formation, but it was less severe than that in CCR4+/+ mice (Figure 6A). The mean linear intercept (MLI) and destructive index (DI) of the lungs were considerably increased by CS exposure in CCR4+/+ mice, but this effect was suppressed in CCR4−/− mice (Figure 6B-C).

**Figure 5.**
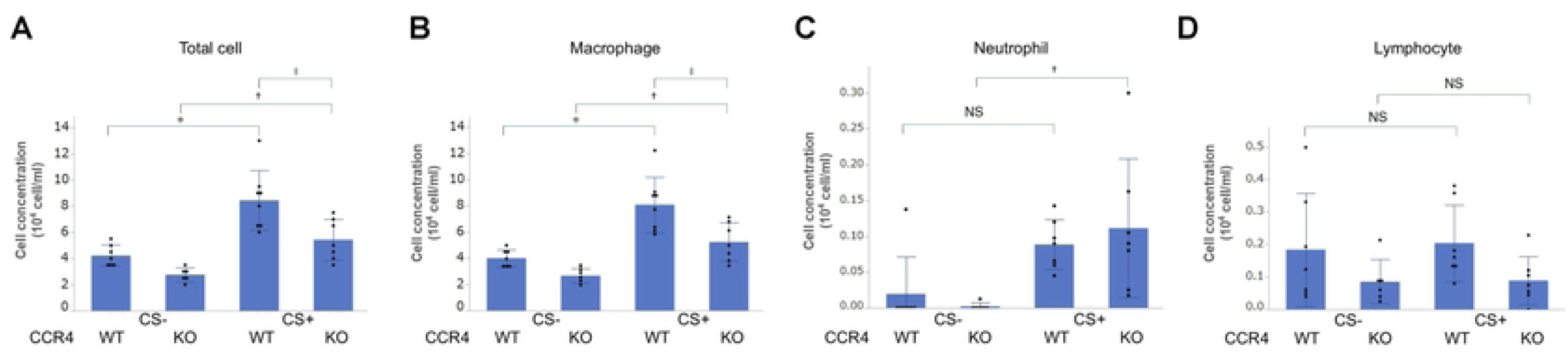
Cell accumulation in mouse lungs due to CS exposure. (A–D) CCR4−/− mice were exposed to air or CS for 2 days, and BAL was performed the next day. (A) The total cell counts in BALF, (B) macrophage count in BALF, (C) neutrophil count in BALF, and (D) lymphocyte count in BALF were quantified. Each group consists of 6–9 mice. Data are expressed as mean ± SD. Statistical differences were examined using the Tukey–Kramer test. \**P* < 0.05 comparing CCR4+/+ mice/air exposure with CCR4+/+ mice/CS exposure. †*P* < 0.05 comparing CCR4−/− mice/air exposure with CCR4−/− mice/CS exposure. ‡*P* < 0.05 comparing CCR4+/+ mice/CS exposure with CCR4−/− mice/CS exposure.

**Figure 6.**
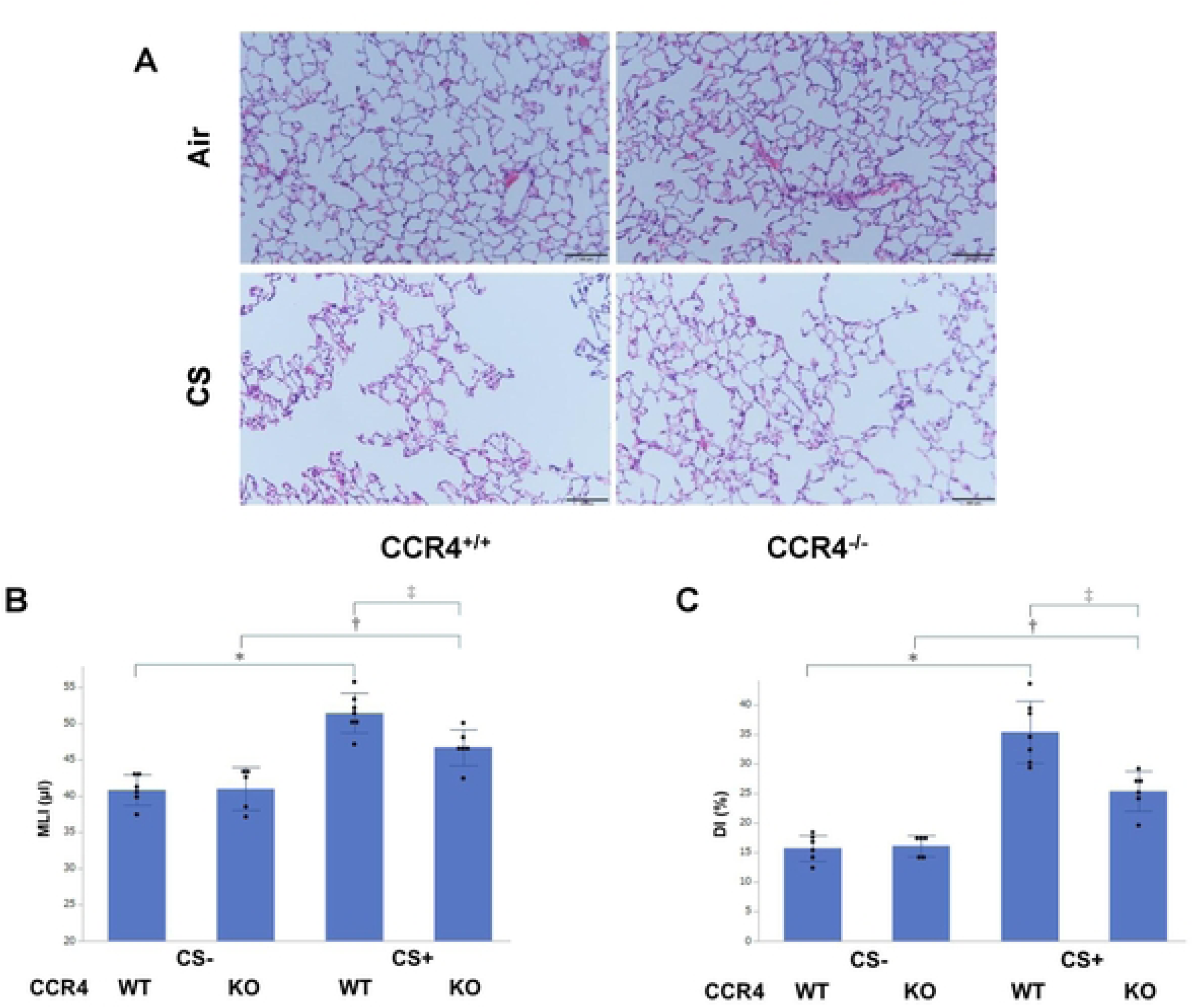
Effect of CCR4 deficiency on CS-induced emphysema in mouse lungs. (A–C) CCR4−/− mice were exposed to air or CS for 24 weeks, and lung tissue samples were collected. (A) Hematoxylin and eosin staining. (B) MLI of the lung sections. Each group consists of 5–7 mice. Data are expressed as mean ± SD. Statistical differences were examined using the Tukey–Kramer test. \**P* < 0.05 comparing CCR4+/+ mice/air exposure with CCR4+/+ mice/CS exposure. †*P* < 0.05 comparing CCR4−/− mice/air exposure with CCR4−/− mice/CS exposure. ‡*P* < 0.05 comparing CCR4+/+ mice/CS exposure with CCR4−/− mice/CS exposure. (C) DI of the lung sections. Each group consists of 5–7 mice. Data are expressed as mean ± SD. Statistical differences were examined using the Tukey–Kramer test. \**P* < 0.05 comparing CCR4+/+ mice/air exposure with CCR4+/+ mice/CS exposure. †*P* < 0.05 comparing CCR4−/− mice/air exposure with CCR4−/− mice/CS exposure. ‡*P* < 0.05 comparing CCR4+/+ mice/CS exposure with CCR4−/− mice/CS exposure.

## Discussion

This study demonstrates that 1) CCR4 is highly expressed on macrophages in human and mouse lungs, and it is consistently expressed regardless of the CS exposure (Figure 1A-D); 2) CCL17 production in mouse lungs was increased by CS exposure (Figure 2A-C); 3) intranasal administration of recombinant CCL17 significantly increased the number of macrophages in BALF, and CCR4 deficiency substantially suppressed the changes (Figure 3A and B); 4) administration of recombinant CCL17 significantly increased the migratory ability of the murine macrophage cell line RAW264.7, and CCR4 knockdown significantly suppressed the changes (Figure 4A-D); 5) CCR4 deficiency considerably suppressed the increase in the number of CS-induced alveolar macrophages (Figure 5A and B); and 6) CCR4 deficiency significantly suppressed CS-induced emphysema formation (Figure 6A-C). The results of this study suggest that one of the underlying mechanisms of emphysema formation is increased CCL17 production in mouse lungs caused by CS exposure and that the CCL17-CCR4 pathway induces macrophage migration to alveoli and increases alveolar macrophages.

Chvatchko et al. previously reported that CCR4 is expressed in macrophages [15]. Furthermore, Belperio et al., in their study of a mouse model of bleomycin-induced pulmonary fibrosis, observed CCR4 expression in macrophages in mouse lung [18]. In the present study, CCR4 expression was also observed in macrophages in mouse lung tissue and BALF and after CS exposure. In the mouse model of CS exposure, increased CCL17 expression was also observed in the whole lung, BALF, and serum [30], and the serum CCL17 levels were higher in current smokers than in those with a history of smoking suffering from COPD [31]. These results are consistent with the findings of the present study, in which CS exposure increased CCL17 mRNA and protein expressions in mouse lungs.

In COPD pathogenesis, lung inflammation caused by the accumulation of macrophages in the alveoli is the most important finding [32]. The number of alveolar macrophages in BALF markedly increased in smokers and was correlated with the severity of emphysema [7–9]. Previous studies have demonstrated a close association between the CCL17-CCR4 pathway and macrophages. In a model of LPS-induced endotoxin shock, CCR4 deficiency was associated with decreased macrophage numbers in the intraperitoneal lavage fluid [15]. CCL17 administration to rats following subarachnoid hemorrhage enhanced macrophage M2 differentiation [16], and a CCR4 inhibitor suppressed monocyte/macrophage migration to the brain tissue in mice following LPS treatment [17]. It has also been reported that CCL17 increases the migration capacity of macrophages in vitro [29]. In the present study, CS exposure increased the production of CCL17 in the lungs (Figure 2A-C), and the increase in the number of alveolar macrophages was significantly suppressed by CCR4 deficiency (Figure 5B). Moreover, as previously reported, recombinant CCL17 stimulation *in vitro* significantly increased the migratory ability of RAW264.7, and CCR4 knockdown significantly suppressed this change (Figure 4A-D). These findings, together with previous studies, suggest that the CCL17–CCR4 pathway plays a pivotal role in macrophage migration in the lungs. Macrophage accumulation worsens lung inflammation and induces emphysematous changes through the production of various inflammatory mediators [33], suggesting that suppression of macrophage accumulation by CCR4 deficiency ultimately reduced emphysematous changes in the lungs in the present study.

This study has several limitations. Previous studies have reported that CCR4 is expressed not only on macrophages but also on neutrophils and lymphocytes [15] and that CCL17 is a known chemotaxis factor for Th2 cells [14]. Neutrophils, macrophages, and lymphocytes are also involved in COPD pathogenesis [34]. In this study, CCR4 expression in macrophages was confirmed by fluorescent immunostaining of alveolar cells in mice. However, the extremely small number of neutrophils and lymphocytes in BALF made it impossible to evaluate the presence of CCR4 via fluorescent immunostaining. Chemokines secreted by lymphocytes may be involved in the increase in alveolar macrophages. Further studies are warranted to elucidate the association between these cells and CCR4 in the development of COPD. In addition, RT-PCR of cytokines was performed in lung tissue collected from mice exposed to CS for 2 days. Although previous studies have reported that CS exposure increases inflammatory cytokines, such as *Tnfα* and *Il1β*, the present study found no significant increase in *Tnfα* and *Il1β* expressions caused by CS exposure.

As we evaluated whole lung homogenates, the results may have been influenced by the inclusion of tissues not involved in inflammation. Moreover, the CCL17-CCR4 pathway is closely associated with the development of bronchial asthma in respiratory diseases [35, 36], and the presence of bronchial asthma is an important factor in the clinical course of COPD [35]. The role of the CCL17-CCR4 pathway in the association between bronchial asthma and COPD is not yet sufficiently understood and thus requires further study.

CCL17 produced by CS exposure acts on CCR4, and its migratory ability increases alveolar macrophages and enhances the formation of emphysema. CCR4 deficiency suppresses CCL17-induced macrophage migration and reduces emphysema, indicating that the CCL17-CCR4 pathway plays a pivotal role in COPD pathogenesis. Targeting the CCL17–CCR4 axis may represent a novel therapeutic strategy for COPD.

## Acknowledgments

The authors would like to thank Emiko Nishidate, Hiroko Sasaki, and Eiji Tsuchida (Department of Cardiology, Pulmonology, and Nephrology, Yamagata University Faculty of Medicine) for their excellent technical assistance. The authors would like to thank Enago (www.enago.jp) for the English language review.

## Author contributions

YM designed the study and wrote the initial draft of the manuscript.

SI analyzed the data and wrote the final draft of the figures.

TK and MF performed immunostaining on human tissue.

YH and TN developed and provided

CCR4 knockout mice and contributed to the analysis and interpretation of CCR4 function.

KF, HMu, MK, HN, MN, and AI performed the animal experiments. YT, YS, and KS experimented on the cultured cell lines.

YA, SN, HO contributed to the data analysis and interpretation.

YM, YH, TN, Hma and SI contributed to data analysis and interpretation and assisted in the preparation of the manuscript.

YM, MW and SI finalized the manuscript.

All authors have contributed to data collection and interpretation, critically reviewed and approved the final version of the manuscript, and are accountable for all aspects of the work, thereby ensuring that questions related to the accuracy or integrity of any part of the work are appropriately investigated and addressed.

## Data availability statement

All data relevant to the study are included in the article and its supplementary information files.

## Conflicts of interest

YM, and AI received lecture fee from AstraZeneca. KS received research grant from Grant-in-Aid for Scientific Research (Grant number 24K19100, 21K16134), lecture fees from AstraZeneca, GlaxoSmithKline K. K., Sanofi, and Novartis Pharma. KF received lecture fee from AstraZeneca, and had stock ownership of GlaxoSmithKline K. K.. HN received research grant from Grant-in-Aid for Scientific Research (Grant number 24K19080, 21K16107). MW received honorarium of session chair from AstraZeneca. SI received research grant from Grant-in-Aid for Scientific Research (Grant number 22K082275), and KYORIN Pharmaceutical Co.,Ltd., lecture fees from AstraZeneca, Boehringer Ingelheim Japan, GlaxoSmithKline K.K., Kracie, Ltd., KYORIN Pharmaceutical, and Novartis Pharma., Sanofi, Raptorproject, Ltd. YH, TN, TK, MF, YT, YS, YA, SN, HO, HM, HM, MK, HN, TN, MN, have no conflict of interest.

## Sources of funding

This study was supported by the Ministry of Education, Science, Sports, and Culture, Japan, Grant-in-Aid for Scientific Research No. 24K19100 and 21K16107 to Sato K.

## Notes

### Competing Interest Statement

I have read the journal's policy and the authors of this manuscript have the following competing interests: YM, and AI received lecture fee from AstraZeneca. KS received research grant from Grant-in-Aid for Scientific Research (Grant number 24K19100, 21K16134), lecture fees from AstraZeneca, GlaxoSmithKline K. K., Sanofi, and Novartis Pharma. KF received lecture fee from AstraZeneca, and had stock ownership of GlaxoSmithKline K. K.. HN received research grant from Grant-in-Aid for Scientific Research (Grant number 24K19080, 21K16107). MW received honorarium of session chair from AstraZeneca. SI received research grant from Grant-in-Aid for Scientific Research (Grant number 22K082275), and KYORIN Pharmaceutical Co.,Ltd., lecture fees from AstraZeneca, Boehringer Ingelheim Japan, GlaxoSmithKline K.K., Kracie, Ltd., KYORIN Pharmaceutical, and Novartis Pharma., Sanofi, Raptorproject, Ltd. YH, TN, TK, MF, YT, YS, YA, SN, HO, HM, HM, MK, HN, TN, MN, have no conflict of interest.

